# Sex- and Genotype-Dependent Asymmetric Changes in Cerebral Blood Flow Following Traumatic Stress and Unilateral Acute Brain Injury in Rats

**DOI:** 10.64898/2026.12.21.775943

**Authors:** Soumyabrata Munshi, Panini S. Patankar, Kelly M. Standifer

## Abstract

Traumatic brain injury (TBI) and post-traumatic stress disorder are frequently comorbid and can develop persistent cerebrovascular dysfunction. However, the effects of biological sex and nociceptin/orphanin FQ (N/OFQ)-NOP receptor signaling on cerebral blood flow (CBF) following concurrent traumatic stress and TBI remain poorly understood. Here we investigated acute changes in CBF in male and female wild-type (WT) and NOP receptor knockout (NOP KO) adult rats following TBI, traumatic stress, and their combination. Traumatic stress was induced using the single prolonged stress (SPS) model in rats, followed, in some animals, by controlled cortical impact (CCI) to induce TBI. Using laser speckle contrast imaging, baseline CBF was measured in both cerebral hemispheres after craniectomy (Cr) and before TBI, and 45 minutes after TBI or sham surgery. Absolute CBF values and the asymmetry index of CBF (AI_CBF_) were evaluated to characterize hemispheric effects of trauma as well as sex- and genotype-dependent cerebrovascular responses. A significant effect of SPS on baseline CBF was found in both hemispheres in WT but not NOP KO rats. TBI produced a substantial reduction in ipsilateral CBF in both WT and NOP KO rats, whereas contralateral CBF increased only in female TBI rats compared to the males. Notably, prior exposure to SPS partially attenuated TBI-induced ipsilateral CBF reduction by approximately 21% in WT males compared to TBI alone. This apparent protective effect of SPS was absent in the females and NOP KO males, suggesting a sex- and NOP receptor-dependent interaction between traumatic stress and TBI. Furthermore, TBI-induced ipsilateral CBF reduction was approximately 25% more severe in WT males than females, a difference that was not observed in NOP KO rats. Analysis of AI_CBF_ demonstrated significant trauma-associated hemispheric perfusion asymmetry in both genotypes, with additional sex-dependent differences in the combined SPS and TBI condition. Taken together, these findings demonstrate that acute cerebrovascular responses to TBI and traumatic stress are influenced by biological sex and NOP receptor signaling. The N/OFQ-NOP system may contribute to sex-dependent regulation of cerebral perfusion and the cerebrovascular response to comorbid traumatic stress and brain injury, highlighting its potential as a therapeutic target for trauma-associated cerebrovascular dysfunction.

## Introduction

Traumatic brain injury (TBI) and post-traumatic stress disorder (PTSD) result from exposure to severe traumatic events, particularly in military personnel, first responders, and individuals involved in accidents or catastrophic life events. TBI is a physical injury to the brain caused by mechanical forces, while PTSD is the most prevalent and severe form of stress-related mental health disorders resulting from psychological trauma.^1–3^ Although distinct, these two conditions are often comorbid.^4,5^ The intersection of TBI and PTSD has become a critical area of study, particularly as they share several pathological mechanisms, including impaired cerebral autoregulation, neuroinflammation, blood-brain barrier disruption, and alterations in cerebral blood flow (CBF). Accumulating evidence suggests that both the conditions involve persistent cerebrovascular dysfunction that contributes to cognitive impairment, emotional dysregulation, and long-term neurodegeneration.^6–9^ CBF is tightly regulated through neurovascular coupling, endothelial signaling, vascular smooth muscle function, and metabolic demand. Disruption of these mechanisms results in changes in regional perfusion, impaired oxygen delivery, and altered neuronal activity.^10–12^

Accumulating evidence also suggests biological sex as an important determinant of cerebrovascular responses following stress and brain injury.^13,14^ Historically, most experimental studies used only male animals because of concerns that hormonal fluctuations in females would increase variability. Consequently, many mechanistic pathways underlying sex-specific cerebrovascular regulation remain poorly understood. Recognition of this bias has prompted greater inclusion of female animals, revealing substantial differences in vascular function, neuroinflammation, and recovery after injury. In humans, women often experience more severe PTSD symptoms following exposure to traumatic stress and poorer functional outcomes after TBI.^15,16^ One exception to that is the finding that focal damage to ventromedial prefrontal cortex and amygdala seemed to provide a protective action against development of PTSD in combat veterans.^17^ Sex differences also likely reflect interactions among sex hormones, age, injury severity, genetics, and psychosocial factors that cannot be fully modelled in laboratory animals.^18,19^ Nevertheless, it is important that underlying sex differences in cerebrovascular responses after TBI and PTSD be identified so that the pathology can be therapeutically targeted in a sex-specific manner as needed.

The nociceptin/orphanin FQ (N/OFQ) system is the fourth branch of the opioid receptor family, comprised of the 17-amino acid neuropeptide N/OFQ and its G-protein-coupled N/OFQ peptide (NOP) receptor.^20^ Unlike classical opioid receptors (mu, delta, kappa), the NOP receptor binds traditional opioid ligands with low or no affinity, and N/OFQ does not activate classical opioid receptors. The NOP receptor is widely expressed throughout the central nervous system, with high density in areas regulating stress, emotion, and autonomic function (e.g., amygdala, hypothalamus, and bed nucleus of the stria terminalis), as well as the cerebral vasculature and cortex. The NOP and its receptor have emerged as critical mediators of cerebrovascular tone, neuroinflammation, stress reactivity and neuropsychiatric conditions.^20–26^ Previous studies from our lab found that the absence of a functional NOP receptor improved functional outcomes in a sex-dependent manner following exposure to the single prolonged stress (SPS) model of PTSD,^27^ and following controlled cortical impact (CCI) modeling TBI.^28^ However, neither of those sex differences studies examined CBF.

Additional studies using wild-type (WT) adult male rats found that NOP receptor antagonism reduced hypoxia and vestibulomotor deficits^29^ and improved CBF after TBI.^30^ Specifically, using the CCI model of mild TBI on parietal lobe in adult male Wistar rats, Al Yacoub et al. found that topical application of an NOP receptor antagonist, SB-612111, increased ipsilateral CBF within 1 – 2 hours post-TBI in a dose-dependent manner, while also increasing the percent change of contralateral CBF when compared to the corresponding sides of the vehicle-treated group.^30^ This suggests that the NOP receptor system can modulate CBF after unilateral TBI to the left parietal cortex. Those findings provided important new insights into NOP modulation of acute CBF changes following CCI but were limited in that they did not 1) include female rats, 2) inform about the absolute changes in CBF post-TBI in both hemispheres, and 3) examine the effect of prior exposure to traumatic stress.

Therefore, this study assessed acute CBF changes in male and female WT and NOP receptor KO rats prior to and after TBI, traumatic stress, and their highly comorbid intersection to test the hypothesis that TBI and traumatic stress affect CBF in a sex- and genotype-dependent manner.

## Materials and Methods

### Animals

Adult male and female WT Wistar Han IGS rats (200 – 250 g at arrival) were obtained from Charles River Laboratories (Wilmington, MA). Adult homozygous opioid related nociceptin receptor 1(*Oprl1) –* TGEM R KO (ORL1^−^/^−^ or NOP receptor KO or NOP KO),^27,28,31,32^ male and female rats on a Wistar Han background were raised from a colony of NOP KO rats (originally obtained from Transposagen, Lexington, KY) that were maintained in the vivarium. NOP KO genotype was confirmed by analyzing ear punch samples from the rats.^28^ All animals were allowed to acclimate in the animal facility at the University of Oklahoma College of Pharmacy with *ad libitum* access to food and water in a 12 h – 12 h light – dark cycle (lights on at 7:00 a.m.) for at least four days before the experiment began. Adult rats were separately group-housed (two – three rats per cage; same sex and genotype), with adult males and females in separate rooms in the vivarium. All animal procedures were approved by the Institutional Animal Care and Utilization Committee of the University of Oklahoma Harold Hamm Health Campus in accordance with the National Institutes of Health Guide for the Care and Use of Laboratory Animals, and the Animal Care and Use Review Office of the Department of Defense.

### Induction of single prolonged stress (SPS)

Upon arrival, rats were randomly assigned to a sham or SPS group. SPS is a widely utilized and accepted pre-clinical model of PTSD in rodents.^33–36^ It was induced following previously published protocols.^37,38^ Briefly, rats were exposed to complete physical restraint in disposable conical plastic holders (DecapiCone, Braintree Scientific, Inc.) for 2 h, followed by forced swimming (in group of 3 rats of the same sex) for 20 min in a cylindrical plexiglass tank (46 cm tall × 20 cm in diameter) filled with water (approximately 22°C) to a depth of 30 cm. After 15 min recovery, rats were exposed to diethyl ether (< 5 min) until loss of consciousness. SPS-exposed rats were returned to the animal facility and single-housed for 7 days with *ad libitum* food and water. For this study, 12 male and 18 female WT rats, and 11 male and 10 female NOP KO rats underwent SPS.

### Induction of TBI by controlled cortical impact (CCI)

A total of 59 WT rats (34 females, 25 males) and 45 NOP KO rats (23 females and 22 males) were used in the study. Body weights on the day of surgery ranged from 220 ± 16 g for females to 291 ± 35 g for males. CCI TBI was performed as previously described for mild TBI following craniectomy.^30,39–42^ The four groups of rats per sex and per genotype for which CBF recordings were obtained following craniectomy include sham control that received only craniectomy (indicated as “Cr”), TBI, SPS, and SPS followed by TBI (indicated as “SPS + TBI”). Briefly, rats were anesthetized by 4% inhalational isoflurane in medical air inside a plexiglass chamber (induction phase) followed by positioning them on an electric heating pad in a stereotaxic apparatus (Stoelting Co., Wood Dale, IL); anesthesia was maintained with 2-2.5% of the inhalational anesthetic gas mixture through an anesthetic mask. Stereotaxic surgery was conducted under aseptic conditions with a midline incision made over the head, exposure of the skull using a skin-retractor and assignment of bregma as a reference. Craniotomy (4-6 mm diameter) was made over the left and right parietal cortices using a handheld drill and the bone flap removed. Impact was delivered at stereotaxic coordinates (−1.8 mm caudal, −3.0 mm lateral from bregma) using the Impact One device (Leica Biosystems, Deer Park, IL) with a flat tip (2 mm diameter). Actuator settings included the following parameters: velocity (3 m/s at 20° angle with the vertical axis), dwell time (100 ms) and impact depth (4 mm). Bleeding was controlled by application of sterile gauze, with a minimum of 15 min allowed for hemodynamic stabilization; body temperature was maintained at 36 – 37.5°C using rectal temperature recording probe attached to a homeothermic temperature control system (Frederick Haer & Co., Bowdoin, ME). The adequacy of the depth of anesthesia was determined by monitoring pedal withdrawal reflex, coloration of mucus membrane, ear, tail, and footpad, and rate and rhythm of respiratory movements at frequent intervals.

### CBF recording using laser speckle contrast imaging (LSCI)

LSCI was used to measure CBF in rats as previously described.^30,43^ Briefly, PeriCam PSI LSCI device (Perimed, Järfälla, Sweden) was positioned on the sagittal plane above the craniectomy site perpendicular to the transverse plane on the dorsal curvature of the brain, with the laser beam focused perpendicularly on the central point separating the two cerebral hemispheres. The distance from the source of the laser beam to the exposed brain surface was adjusted and kept constant at a height of 13 cm throughout recording. CBF was recorded with LSCI after hemodynamic stabilization as illustrated in **Fig. 2** and analyzed offline.

### CBF analysis

Elliptic regions of interest (ROI), approximately 4 mm (height) x 2 mm (width) were drawn over each side of the brain, attributing left side as ipsilateral (ipsi.) and right side as contralateral (contra.) over the real-time color-coded perfusion images using the PIMsoft software (Perimed, Järfälla, Sweden). The medial border of each ROI on each side was placed at 0.7 – 1 mm from the sagittal plane on each brain image. Absolute values of CBF expressed in perfusion units (P.U.) were directly obtained from the software. Asymmetry Index of CBF (AI_CBF_) was calculated as described^44^: AI_CBF_ = [(CBF_ipsi._ – CBF_contra._) / (CBF_ipsi._ + CBF_contra._)] * 100.

### Statistical analysis

Statistical analyses were performed using Prism v.10.5.0 (GraphPad Software, Boston, MA). Datasets were checked for outliers using Grubb’s test.^45,46^ One statistical outlier was detected from the male WT TBI group and one from the female WT SPS group based upon ipsilateral CBF values; values from these rats were excluded from all subsequent analyses. Baseline analysis was performed by two-way ANOVA with Uncorrected Fisher’s LSD *post hoc* test for sex x SPS. All other comparisons were made by two-way ANOVA with Tukey’s multiple comparisons *post hoc* test. CBF values are expressed in perfusion units (P.U.). All values are expressed as mean ± SD. The sample size was based upon published results obtained by using the same method of CBF determination in rodents and generally ranged from N = 5-9/group.^30,47–50^ Statistical significance was set at *p* < 0.05.

## Results

### Experimental Design

Rats were randomly assigned to groups prior to surgery or traumatic stress since the SPS protocol was performed prior to TBI (See **Figs. 1**, **2)**. Induction of traumatic stress was performed between 10:00 a.m. and 4:00 p.m. on day 1, while induction of TBI and CBF recordings were performed between 8:00 a.m. and 7:00 p.m. of day 7, both of which occurred during the light phase of the light – dark cycle.

**Fig. 1:**
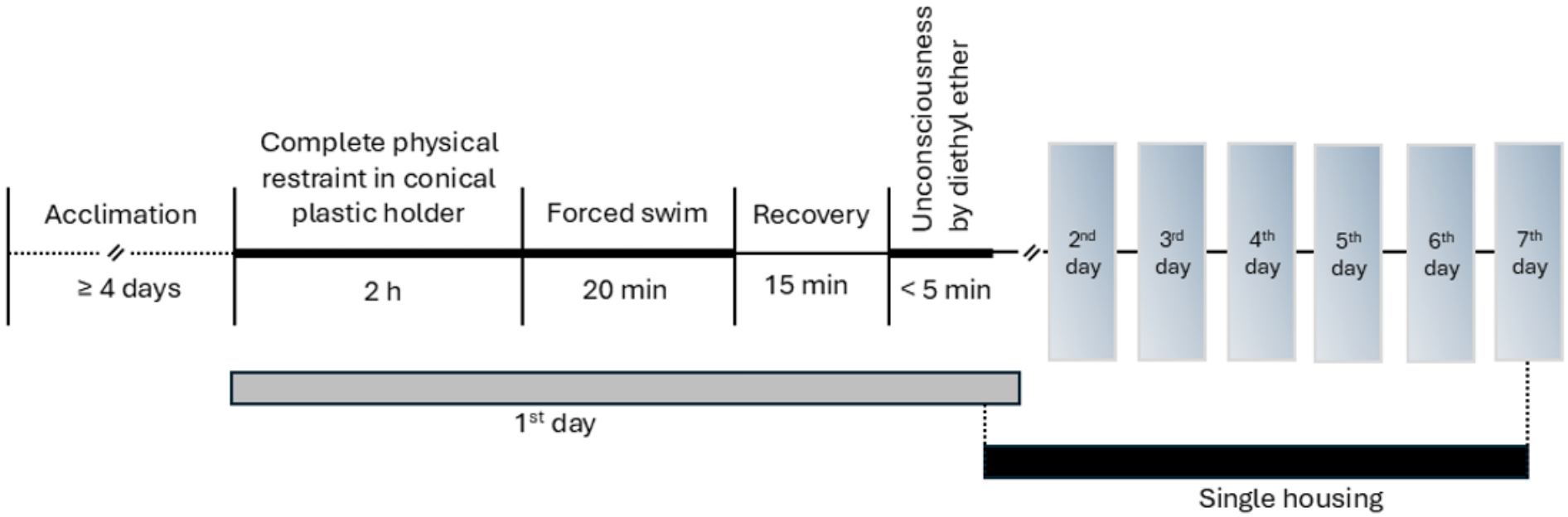
Timeline for induction of traumatic stress. After at least 4 days of acclimation in the vivarium, some rats were exposed to the SPS paradigm. On the first day of SPS, rats underwent a 2-h complete physical restraint in conical plastic holders followed by a 20-min forced swim. After a short drying period, rats were rendered unconscious by diethyl ether. Upon awakening, they were single housed for seven days prior to craniectomy or TBI as described in the methods.

**Fig. 2:**
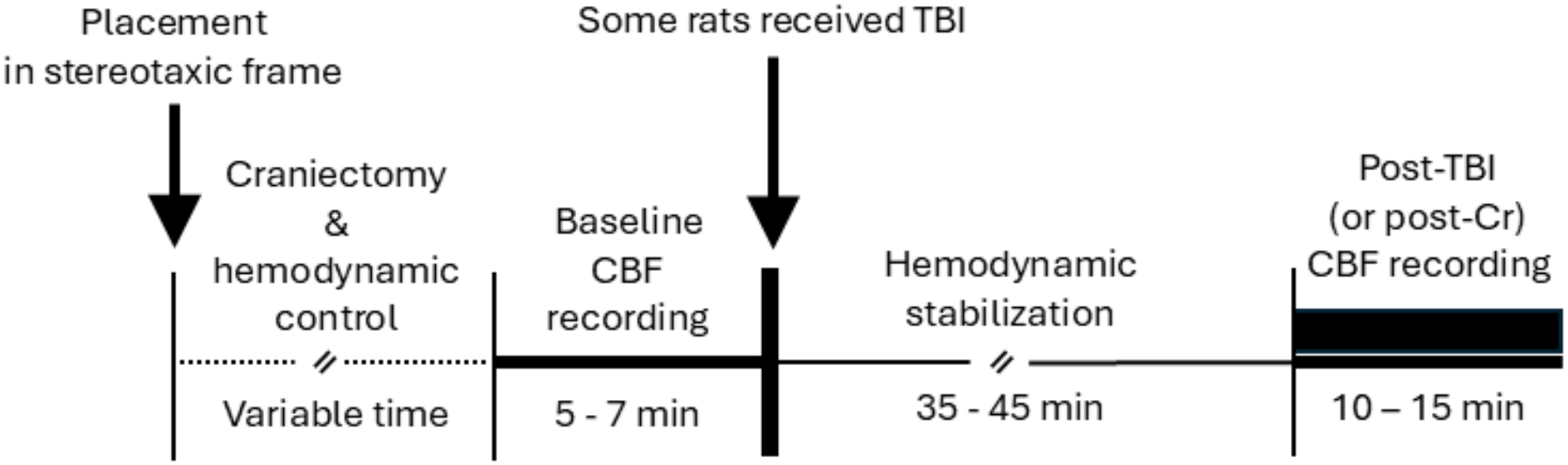
Timeline for CBF assessment. Prior to craniectomy surgery, half the rats were exposed to SPS or sham stress (never left their cage) and were randomly assigned to subsequently receive TBI or Cr (non-TBI). Once hemodynamic control was obtained following craniectomy, baseline CBF recording was performed for 5-7 min in each rat, after which half of them underwent CCI TBI (TBI or SPS + TBI groups) or were maintained on anesthesia following baseline assessment (Cr or SPS). After 35 – 45 min stabilization, CBF was recorded for 10-15 min in both the left and the right hemispheres using LSCI. Four groups of rats of each genotype and sex were generated for the study: Craniectomy only (Cr, sham), TBI, SPS, and SPS + TBI.

### Baseline CBF increased by prior exposure to SPS in WT rats

Following baseline CBF assessment (**Fig. 3A** and **Fig. 3C**), rats of each sex and genotype were randomly assigned to (or remained in) one of four groups (Cr, TBI, SPS or SPS + TBI); rats from two of those groups subsequently received TBI (TBI and SPS + TBI). Baseline data were compared by two-way ANOVA with sex and SPS as independent variables. For WT rats, analysis of baseline ipsilateral CBF, though exhibiting no significant *post hoc* differences between groups, revealed a significant effect of SPS [F (1,55) = 5.189, *p* = 0.0266] (**Fig. 3A**). CBF values in SPS rats ranged from 8% higher in females to 13% higher in males, compared to Cr. No effect of sex [F (1,55) = 1.321, *p* = 0.2554] or interaction of sex and SPS was found [F (1,55) = 0.2023, *p* = 0.6546].

**Fig. 3:**
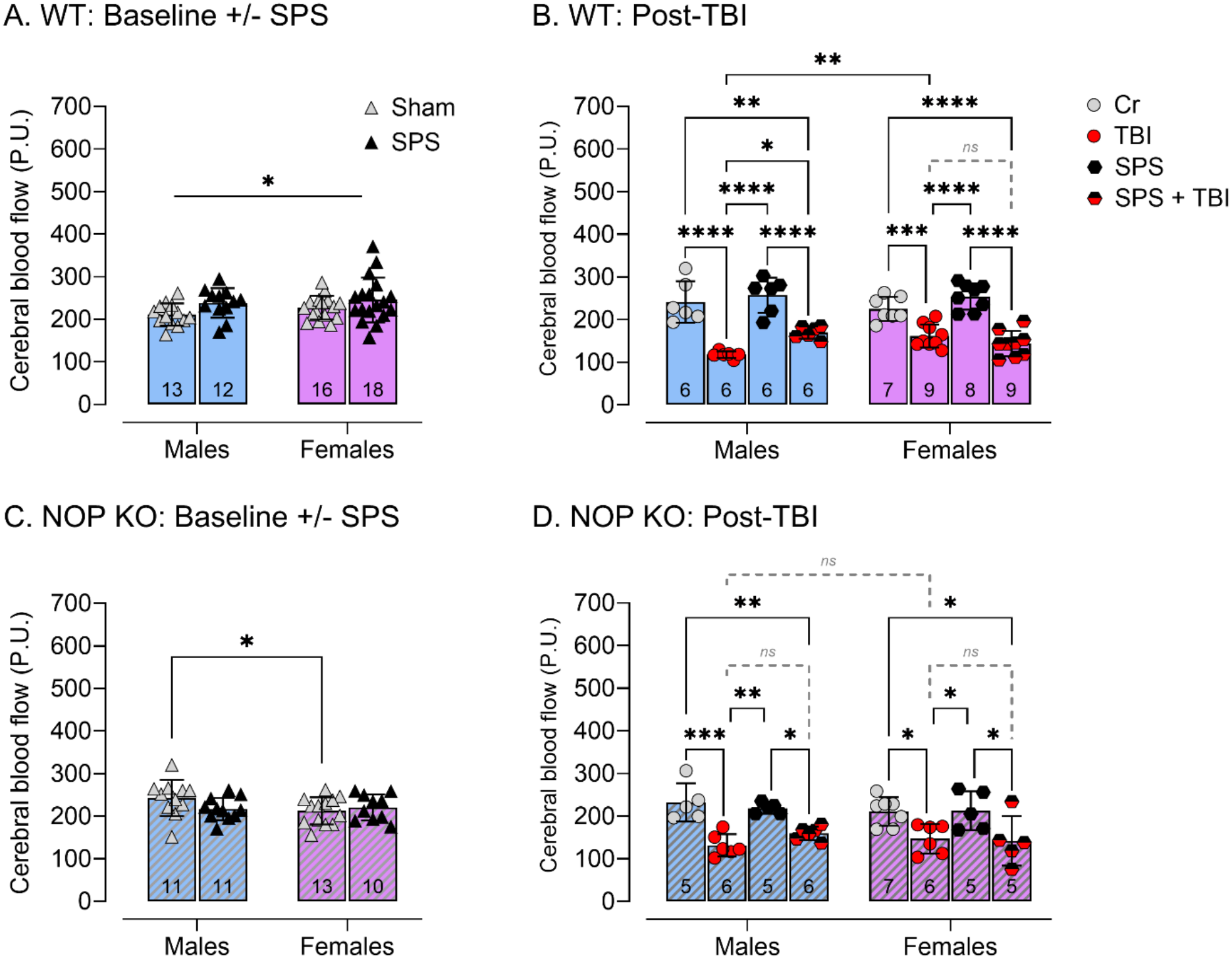
TBI revealed sexual dimorphism of ipsilateral CBF in WT, but not in NOP KO, rats. Ipsilateral CBF was measured before TBI or sham TBI (baseline) and after Cr (Sham) and SPS rats were randomly assigned to a TBI group: Cr, TBI, SPS, and SPS + TBI. **(A)** Baseline ipsilateral CBF in WT rats prior to TBI exhibited a significant effect of SPS (*p* = 0.0266) as represented by the flat line. **(B)** CBF changed 20% less with TBI in male rats with SPS compared to those receiving TBI alone, while no difference was noted in WT females. In addition, TBI reduced ipsilateral CBF in male WT rats over 25% more than it did in female WT rats. (**C)** *Post hoc* analysis of baseline ipsilateral CBF values in NOP KO Cr rats indicated that CBF was 14% higher in males than in the female Cr group (*p =* 0.0329). **D.** CBF values post-TBI in NOP KO rats showed similar changes in males and females except that SPS + TBI CBF in males did not differ from TBI and the sex differences that were present between WT TBI rats were absent in the NOP KO rats. The dashed line with *“ns”* indicates comparison between the same group in the other sex was not significantly different. Blue bars indicate WT males; pink bars indicate WT females; hatched bars represent NOP KO rats. Values within the bars indicate number of rats per group. Error bars represent mean ± SD. \**p* < 0.05; \*\**p* < 0.01; \*\*\**p* < 0.001; \*\*\*\**p* < 0.0001.

Baseline ipsilateral CBF in both male and female NOP KO rat groups (Sham and SPS) were compared as described above. While baseline values did not differ between male Cr and SPS groups, baseline CBF in the male NOP KO Cr group was 14% higher than that of the NOP KO Cr females (*p* = 0.0329; **Fig. 3C**). No significant overall effect of sex, SPS or an interaction was noted.

### Ipsilateral CBF declines more in male WT rats than females following TBI, and SPS reduces extent of CBF decline

CBF values obtained 45 min after sham (Cr, SPS) or TBI procedure (TBI, SPS + TBI) in WT and NOP KO groups are reflected in **Fig. 3 (B, D)**. Two-way ANOVA of WT rats revealed a significant interaction of sex and trauma [F (3,49) = 3.586, *p* = 0.0201] and effect of trauma [F (3,49) = 47.020, *p* < 0.0001], but no effect of sex [F (1,49) = 0.003, *p* = 0.9566]. In males, CBF decreased over 50% in the TBI alone group (*p* < 0.0001) compared to Cr but decreased only by 30% in the SPS + TBI group (*p* = 0.0011). Thus, recent exposure to traumatic stress (SPS) blunted CBF loss following TBI by 21% in the SPS+TBI group compared to TBI (*p* = 0.0314). Additionally, CBF in SPS rats differed from TBI and SPS + TBI groups (*p* < 0.0001), respectively, but did not differ from that in Cr rats (*p* = 0.9419).

While CBF in females dropped following TBI (*p* = 0.0010) compared to Cr, its decline was 25% less than that caused by TBI in males (*p* = 0.0096; **Fig. 3B**). Of note, the ‘protection’ or ‘rescue’ of CBF in male rats receiving SPS prior to TBI compared to TBI was ***not*** afforded to females (*p* = 0.7831; **Fig. 3B**). As noted in males, females exhibited no difference in CBF between Cr and SPS groups (*p* = 0.3878).

### Ipsilateral CBF exhibits no sexual dimorphism in NOP KO rats following TBI in presence and absence of traumatic stress

Analysis of CBF values from male and female NOP KO groups (Cr, TBI, SPS, and SPS + TBI) 45 min following Cr or TBI revealed a significant effect of trauma type [F (3,37) = 16.080, *p* < 0.0001], but no significant interaction between sex and trauma [F (3,37) = 0.6148, *p* = 0.6098] or significant effect of sex [F (1,37) = 0.4623, *p* = 0.5008] (**Fig 3D)**. In contrast to the findings in the WT rats, no *post hoc* differences between male NOP KO TBI and SPS + TBI groups were noted (*p* = 0.5354), as SPS provided no buffering of CBF loss. In males, CBF decreased over 40% with TBI alone (*p* = 0.0002) and decreased over 30% in the SPS + TBI group (*p* = 0.0099) compared to Cr. As noted in WT male rats, CBF did not differ between SPS and Cr groups (*p* = 0.9285); CBF in SPS rats was higher compared to TBI (*p* = 0.0016) and SPS + TBI groups (*p* = 0.0484), respectively (**Fig. 3D)**. Although WT rats demonstrated a sex difference in CBF after TBI (**Fig. 3B**), no sex difference was found in the NOP KO male and female rats (*p* = 0.4672; **Fig. 3D**). As seen in WT females, CBF declined to the same extent in TBI and SPS + TBI groups in female NOP KO rats, but they each saw a significant reduction compared to Cr (*p* < 0.0135) and *p* < 0.0113), respectively.

### Contralateral CBF increases in females with TBI in WT rats compared to males

Al Yacoub et al. (2023) reported no changes in contralateral CBF in WT males at 45 min post-TBI^30^; this study extended that assessment to include comparisons with other types of trauma, genotype and female rats. Contralateral baseline CBF was obtained in male and female WT and NOP KO rats (Cr and SPS,) and analyzed by two-way ANOVA with sex and SPS as independent variables (**Fig. 4A, C**). As noted ipsilaterally, analysis found a significant effect of SPS [F (1,55) = 0.5.258, *p* = 0. 0257] as indicated by the flat line, but no effect of sex [F (1,55) = 0.5751, *p* = 0.4515] or of an interaction of sex and SPS [F (1,55) = 0.3673, *p =* 0.5470] on baseline contralateral blood flow in male and female WT rats (**Fig. 4A)**. In this hemisphere, however, the effect of SPS was more pronounced with *post hoc* increased CBF in female SPS compared to sham females (*p =* 0.0302).

**Fig. 4:**
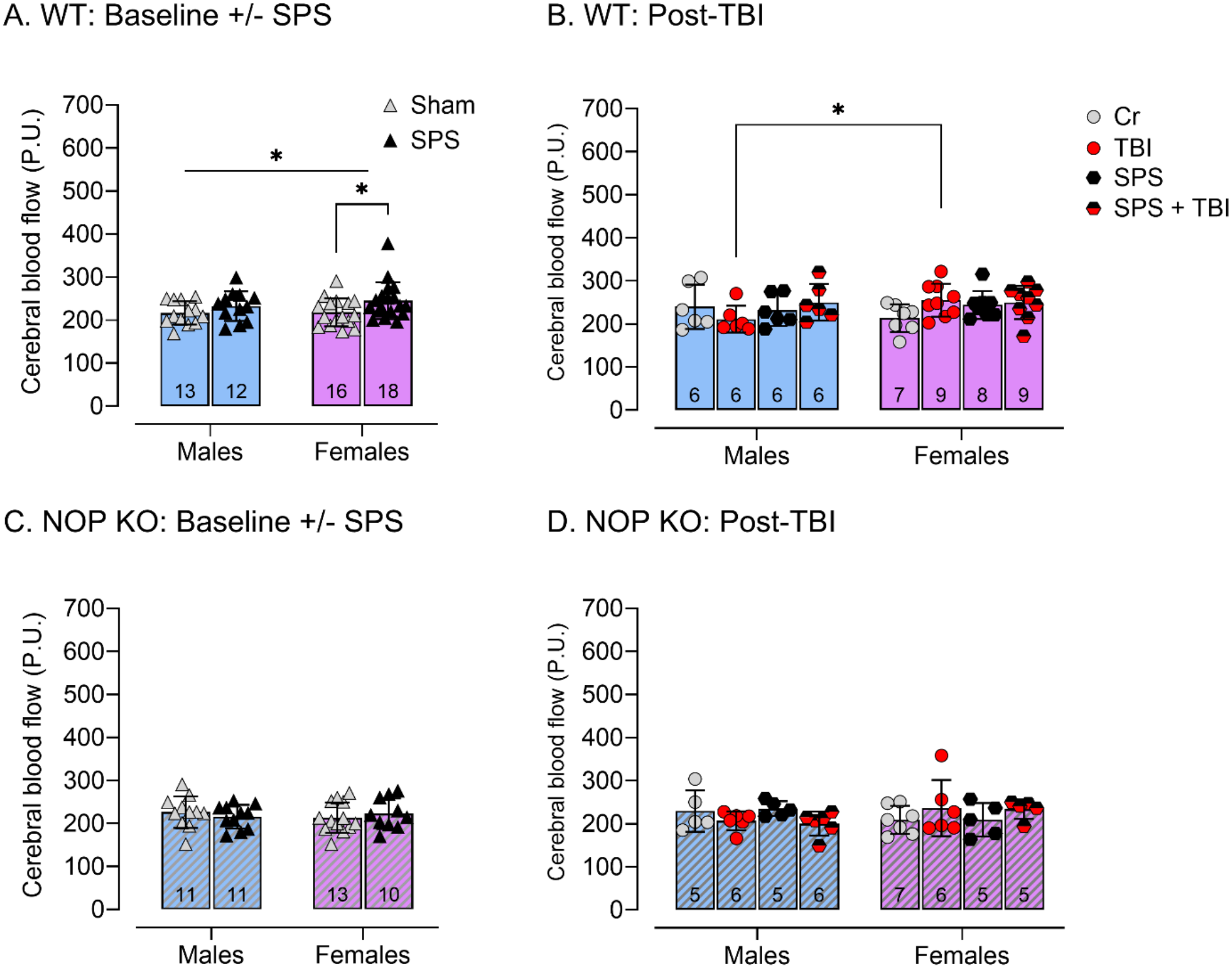
Contralateral CBF is unaffected by TBI in WT and NOP KO rats. Contralateral CBF was measured after Craniectomy (pre-TBI) and following TBI in all four NOP KO groups, Cr, TBI, SPS, and SPS + TBI. (**A**) Contralateral baseline CBF in WT rats prior to TBI exhibited a significant effect of SPS (*p* = 0.0257), as shown by the flat line. SPS females also showed 12% higher CBF compared to sham (*p* = 0.0302). (**B**) Female CCI showed 21% higher CBF than male CCI rats (*p* = 0.0328). One statistical outlier was excluded from the female baseline WT SPS group. **(C)** Baseline contralateral CBF values in NOP KO rats did not differ between groups. **(D)** Post-TBI, no difference in contralateral CBF values in NOP KO rats were noted. The dashed lines with *“ns”* indicate comparisons among similar groups between sexes and genotypes. Blue-patterned bars indicate NOP KO males; pink-patterned bars indicate NOP KO females. Values within the bars indicate number of rats per group. Error bars represent mean ± SD. \**p* < 0.05.

Similar results were obtained in contralateral hemispheres of WT males and females following TBI (**Fig. 4B**) as seen ipsilaterally: contralateral CBF in female WT rats was 21% higher than contralateral CBF in WT males (*p* = 0.0328; **Fig. 4B**). No interaction between sex and trauma [F (3,49) = 2.038, *p* = 0.1207], effect of sex [F (1.49) = 0.5147, *p* = 0.4765] or effect of trauma [F (3,49) = 0.9274, *p* = 0.4346] were found.

Baseline contralateral CBF values were similar between NOP KO male and female sham and SPS groups after craniectomy (**Fig. 4C)**. Unlike baseline CBF ipsilaterally (**Fig. 3C)**, no *post hoc* differences nor interaction between sex and trauma [F (1,41) = 0.9995, p = 0.3233] was evident (**Fig. 4D**). Furthermore, following TBI, there was no group differences. No significant interaction between sex and trauma [F (3,37) = 0.1381, p = 1.952], effect of sex [F (1.37) = 0.1315, *p* = 0.7190], nor effect of trauma [F (3,37) = 0.0408, *p* = 0.9888] were noted **Fig. 4D)**.

### Asymmetry index of CBF in WT and NOP KO rats following trauma and polytrauma exhibits dimorphism based on sex and genotype

Because hemispheric differences in CBF resulting from one or more types of trauma were noted, the asymmetry index of CBF (AI_CBF_) was utilized to quantify interhemispheric differences in cerebral perfusion following trauma and to evaluate potential sex- and genotype-related differences in cerebrovascular responses. The AI_CBF_ of Cr, TBI, SPS, and SPS + TBI in male and female WT and NOP receptor KO rats was calculated from the CBF values obtained in **Figs 3 & 4 (B, D)** and was analyzed and presented in **Fig. 5**.

**Fig. 5:**
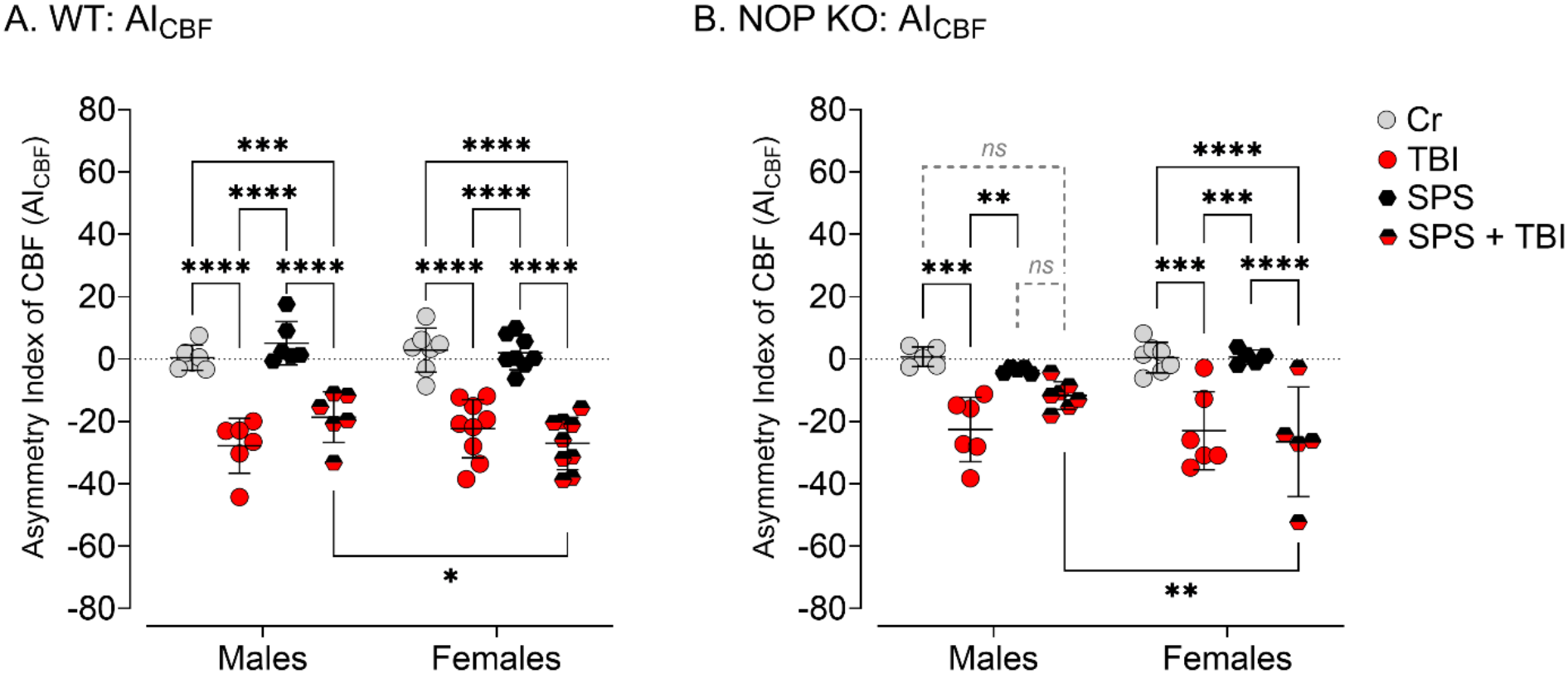
Asymmetry index of CBF (AI_CBF_) after TBI is sex- and genotype-dependent. Females, but not males, showed identical decrease in AI_CBF_ following TBI in NOP KO compared to WT group. **(A)** In WT rats, AI_CBF_ in both males and females decreased similarly after TBI in absence and presence of SPS when compared to the Cr and SPS groups; however, the AI_CBF_ of female polytrauma (SPS + TBI) group was significantly less than in male polytrauma group (8%; *p* = 0.0364), consistent with results from Fig. 3B that prior exposure to traumatic stress provided little to no protection against SPS + TBI-induced decreases in CBF in females as compared to the males. **(B)** By contrast, AI_CBF_ showed sex differences in the NOP KO rats. In both males and females, AI_CBF_ decreased after TBI in absence of SPS compared to Cr as well as SPS group; however, female polytrauma (SPS + TBI) group showed decrease in AI_CBF_ compared to both Cr and SPS groups, but these were absent in the males. Furthermore, irrespective of genotype, the reduction of AI_CBF_ of females were significantly more compared to males. One statistical outlier was identified and excluded from the male WT TBI group. (Note that analysis with all data points (i.e., without excluding the outlier) also reveals the same statistical output and significance, suggesting that the AI_CBF_ data are robust and are not influenced by any single extreme data point). The dashed lines with *“ns”* indicate a lack of significance in the NOP receptor genotype compared to WT. \**p* < 0.05; \*\**p* < 0.01; \*\*\**p* < 0.001; \*\*\*\**p* < 0.0001.

A significant effect of trauma [F (3,49) = 61.04, *p* < 0.0001] was found in WT rats (**Fig. 5A)**, but no significant interaction between sex and trauma [F (3,49) = 1.918, *p* = 0.1389] nor effect of sex [F (1,49) = 0.7125, *p* = 0.4027] was noted. In the males, Tukey’s multiple comparisons *post hoc* test revealed a 25% decrease in AI_CBF_ in TBI (*p* < 0.0001) and 18% decrease in AI_CBF_ in SPS + TBI (*p* = 0.0002) groups compared to Cr. In addition, the AI_CBF_ in TBI and SPS + TBI groups decreased 30% and 24%, respectively, compared to the SPS group (*p* <0.0001). No differences between Cr and SPS AI_CBF_ were found.

Similar results were noted in WT females. AI_CBF_ values decreased 25% in TBI (*p* < 0.0001) and 30% in SPS + TBI (*p* < 0.0001) groups compared to the Cr group and decreased 25% (TBI) and 29% (SPS + TBI group) compared to the SPS group (*p* < 0.0001). Despite what was noted in ipsilateral and contralateral CBF, no sex differences in AI_CBF_ of TBI groups was found. However, the AI_CBF_ of the female polytrauma (SPS + TBI) group was significantly less than in males exposed to SPS + TBI (8%; *p* = 0.0297), consistent with results from **Fig. 3B** that prior exposure to traumatic stress provided little to no protection against SPS + TBI-induced decreases in CBF in females as it did in males (**Fig. 3B**; **Fig. 5A**).

Employing this analysis in NOP KO rats helps to understand the regulatory contribution that the NOP receptor provides during traumatic stress and TBI (**Fig. 5B**). Like findings in WT rats, a significant effect of trauma [F (3,38) = 21.630, *p* < 0.0001] was found without interaction of sex and trauma [F (3,38) = 2.557, *p* = 0.0695] or effect of sex [F (1,38) = 1.171, *p* = 0.2860]. Tukey’s multiple comparisons *post hoc* test revealed a 23% decrease in AI_CBF_ in male NOP KO TBI rats (*p* = 0.0005) compared to Cr rats, and a 20% decrease in AI_CBF_ in TBI compared to SPS (*p* = 0.0054). Unlike with WT rats, no difference was found between AI_CBF_ in the SPS and the SPS + TBI groups (*p* = 0.5349) in male NOP KO rats.

However, the difference between SPS and SPS + TBI groups seen in WT females was maintained in NOP receptor KO females; the AI_CBF_ in TBI (*p* = 0.0001) and SPS + TBI groups (*p* < 0.0001) were 23% less than Cr, and 23-24% less than the SPS group (*p* = 0.0004 and < 0.0001, respectively). Interestingly, the significant difference in AI_CBF_ between WT male and female SPS + TBI rats also was noted in the NOP KO rats, with 11% lower AI_CBF_ in females than in NOP KO males (*p* = 0.0060).

## Discussion

In this study we report changes in CBF between hemispheres of male and female WT and NOP receptor KO rats after traumatic stress and/or TBI using LSCI. To our knowledge, the only previous study that recorded CBF after TBI in rodents did not measure it until 3 days post-impact.^50^ Thus, ours is the first study to document acute CBF changes following experimental TBI (within hour) or traumatic stress in female rodents. Furthermore, our study is also the first to assess sex- and NOP receptor genotype-dependent asymmetric changes in acute CBF after TBI, traumatic stress and polytrauma.

Traumatic stress was a significant factor in baseline CBF in both hemispheres of WT, but not in NOP KO, rats. While we did not directly assess genotype in the overall analysis, genotype-specific *post hoc* differences were noted (**Fig. 3C**, **4A**). The loss of a functional NOP receptor resulted in 26% lower baseline ipsilateral CBF in females than males (**Fig. 3C**). Contralaterally, baseline CBF in WT female SPS rats was significantly higher (+12%) than in those receiving sham treatment (**Fig. 4C),** while no effect of SPS was noted in NOP KO rats.

Trauma was a significant factor in CBF in both genotypes as TBI decreased ipsilateral CBF in the absence and presence of traumatic stress, both in males and females (**Fig. 3)**. A major difference between the two genotypes is that while sex was not a significant factor by itself, a significant interaction between trauma and sex was found in WT rats (**Fig. 3B**), but not in NOP KO rats (**Fig. 3D**). For example, a reduction of CBF by TBI in WT male rats was partially rescued (∼22%) in the presence of comorbid traumatic stress (**Fig. 3B**), but no protection was afforded to female rats. In addition, TBI reduced ipsilateral and contralateral CBF in WT male rats ∼27% more than females (**Fig. 3B**, **4B**), but this was not seen in NOP KO rats (**Fig. 3D**, **4D**).

An earlier study using laser Doppler flowmetry reported a 34% decrease in CBF in the pericontusional region around the TBI impact site in 9-week-old male mice immediately after impact (in seconds) that produced a maximum reduction of 53% by 3 hours post-injury; CBF gradually improved over 3 days, and increased above baseline levels in 4 weeks.^51^ Although velocity (3.6 m/s) and angle (12°) were slightly different in that study, the impact site was similar to our present study. We see a 51% decrease in CBF after TBI in WT male rats (**Fig. 3B**), suggesting a similar pattern of TBI-induced effect in rats.

Our finding in male WT rats that prior exposure to traumatic stress limited the drop in CBF after TBI compared to those who received TBI only (**Fig. 3B**) has clinical implications as these two conditions are often comorbid. Studies of human patients with PTSD found that CBF decreased in medial prefrontal cortex but increased in hippocampus and amygdala compared to a control group of patients, suggesting regional differences in blood flow occur after traumatic stress.^52,53^ One study with adult male Wistar rats found mixed responses of CBF detected by laser Doppler flowmetry after traumatic stress, with CBF in susceptible rats dropping 16% while that in resilient rats increasing 18%.^54^ CBF is regulated by perivascular neurotransmitters such as dopamine and inflammatory cytokines (e.g., IL-1, IL-6, TNF),^55–57^ their dynamic alterations after traumatic stress and TBI may contribute to the CBF changes that we observed. This is supported by the fact that TBI and PTSD affect chemokine/cytokine homeostasis in the brain, thereby each producing a neuroinflammatory milieu,^58–61^ that may differ from the other. In addition, traumatic brain swelling is a known mechanism by which TBI decreases CBF via pericyte contractions.^62–64^ TBI also causes reactive pericytosis in cerebral cortex following initial decline of PDGFRβ-positive pericytes.^65^ Since direct studies linking effects of stress and PTSD on pericyte function are lacking, it would be intriguing to investigate this aspect to identify the mechanistic underpinning of the CBF changes in the context of our findings (**Fig. 3B**).

Another important aspect of our study is the almost 25% greater reduction of CBF following TBI in WT males compared to female rats at this acute time point (**Fig. 3B**). This observation suggests that biological sex may influence cerebrovascular vulnerability following brain injury. Several physiological mechanisms could potentially explain this difference, including variations in myogenic reactivity, endothelial signaling, neurovascular coupling, metabolic vasoregulation, including the presence of estrogen.^66^ Sex differences in cerebral autoregulation following TBI have been observed in both humans and animals.^19,67,68^ Female rats exhibit greater increases in CBF in response to elevated cerebral perfusion pressure (CPP) than males, likely due to structural and mechanical differences in the middle cerebral artery.^69^ These differences, including reduced vascular smooth muscle cells, increased collagen, and altered vessel elasticity, impair the ability of female cerebral vessels to constrict in response to increased CPP. In contrast, males maintain more effective vascular constriction. Therefore, the increase in CPP resulting from reduced intracranial pressure after craniectomy may explain the sex differences in CBF observed following TBI in our study. Although further studies are needed to confirm this mechanism, our data shows that this sex difference of CBF between the TBI groups disappears in NOP receptor KO rats (**Fig. 3D**), suggesting that NOP receptors provide an important contribution to this sex difference.

Previous studies demonstrated that N/OFQ differentially modulates cerebral vascular tone: N/OFQ induces pial artery *dilation* through potassium-channel-dependent mechanisms under physiological conditions; however, following brain or other hypoxic injury, N/OFQ contributes to *impaired* cerebral hemodynamics and altered cerebrovascular responses resulting from vasoconstriction.^68,70^ These findings indicate that N/OFQ modulation of cerebral circulation depends on the condition of the brain. For instance, N/OFQ expression increases in neurons of the rat cerebral cortex following TBI, supporting the involvement of this neuropeptide in the post-traumatic response.^71^ This role is further supported by the ability of a NOP receptor antagonist administered 30 – 60 min post-blast injury to reduce blast-associated hypoxia and altered signaling proteins in vestibulomotor-related brain regions.^29^ The disappearance of the sex difference in CBF in NOP KO rats in our study is particularly significant. It suggests that functional NOP receptors contribute to sex-dependent cerebrovascular responses following TBI. One possibility is that NOP receptor signaling interacts with sex-dependent endothelial and vascular regulatory mechanisms, resulting in greater impairment of cerebral perfusion in males.

Myogenic reactivity is an important mechanism of cerebral autoregulation allowing cerebral arteries to adjust their diameter in response to changes in intravascular pressure, and endothelial signaling also contributes to the regulation of cerebral vascular tone through the release of vasoactive mediators, particularly nitric oxide (NO),^68,72–74^ and estrogen is known to reduce myogenic tone in rat cerebral arteries via NO-dependent mechanism.^75^ Myogenic control of cerebral resistance vessels is impaired after TBI resulting in myogenic autoregulatory dysfunction of cerebral arteries.^76–78^ Therefore, sex-dependent differences in myogenic reactivity, endothelial function and NO signaling could potentially contribute to the relatively preserved CBF observed in the WT female rats (**Fig. 3B**). N/OFQ modulates cerebral hemodynamics after TBI and hypoxia-ischemia via several mechanisms that include reduction of vasodilator prostaglandins (PGI_2_, PGE_2_), potentiation of vasoconstrictor prostaglandins (TXA_2_, PGF_2a_), impaired NMDA-receptor mediated cerebro-vasodilation and NO.^68,70^ However, additional experiments are needed to establish whether this NOP receptor-mediated modulation differs in females.

While WT male rats showed an elevated ipsilateral CBF after TBI in the group pre-exposed to traumatic stress compared to the group not pre-exposed to the stress (**Fig. 3B**), this difference among the groups was not present in the NOP KO male rats (**Fig. 3D**), suggesting the involvement of the NOP system in the effect of improving CBF after TBI in presence of stress. Additionally, although the AI_CBF_ after TBI, when compared to the corresponding Cr groups, decreased similarly in both the WT and NOP KO rats not pre-exposed to the stress, the protection in the polytrauma group was abolished only in the NOP KO rats pre-exposed to the stress (**Fig. 5**). These findings support a regulatory role of the NOP system on the myogenic responses in cerebral arteries, especially the middle cerebral artery, in males but not in females. Furthermore, the presence of such sex differences in CBF in WT rats, but not in NOP KO rats, also suggest that this regulatory effect of the NOP system, is active in males but not in females (**Figs. 3B, 3D & 5**). Our additional findings that the male NOP KO rats showed higher baseline ipsilateral as well as contralateral CBF than the female NOP KO rats in the Cr group (**Figs. 3C & 4C**) also support this speculation.

We acknowledge that our study has some limitations. First, due to concerns related to the availability of breeders, we could not increase the number of NOP KO rats beyond the minimum that was required to detect CBF changes^30^. However, the relative standard error of mean (RSE) in our dataset ranged from 3 – 18% (average RSE 8%) for ipsilateral CBF, and from 3 – 11% (average RSE 7%) for contralateral CBF among the NOP KO rats, demonstrating sufficient precision to reliably estimate the CBF means among the groups. Second, we did not investigate the estrous stages of the female rats in our study because we wanted to prevent introduction of potential confounding effect of the additional stress of vaginal lavage required for the procedure. It would be important to investigate that aspect in future studies. Third, we are unable to conclude any potential effect of isoflurane on the CBF recorded in the study as we did not monitor blood parameters during the procedures; however, having the Cr groups that were treated with similar conditions allows us to eliminate any such effects. Future studies monitoring blood anesthetic levels and other intra-operative parameters would be helpful for concrete evidence.

## Conclusion

In conclusion, this experimental study demonstrates for the first time that prior exposure to a PTSD-like stressor alters the CBF response to TBI in males, but not females, by limiting the extent of CBF reduction. The protective effect of prior stress in males, compared to TBI alone, is lost in the absence of the NOP receptor. Notably, in the absence of the NOP receptor, prior stress worsens the loss of CBF following TBI in females – which showed no difference in WT rats. Taken together, these findings demonstrate that acute cerebrovascular responses to TBI and traumatic stress are influenced by biological sex and NOP receptor signaling. Thus, the N/OFQ-NOP system may contribute to sex-dependent regulation of cerebral perfusion and the cerebrovascular response to comorbid traumatic stress and brain injury, highlighting its potential as a therapeutic target for trauma-associated cerebrovascular dysfunction for these two debilitating, and often comorbid, conditions.

## Transparency, Rigor, and Reproducibility Summary

Animals were randomly allocated to sham or SPS groups, and after 7 days all received craniectomy (Cr). Sham and SPS animals were randomly assigned to remain in Cr or to also receive TBI, resulting in the four groups used in the study (Cr, TBI, SPS, SPS + TBI); knockout animals were randomly assigned based on their availability. The sample size was based upon published results obtained by using the same method of CBF determination in rodents and generally ranged from N = 5-9/group.^30,47–50^ SPS was induced with three rats each time since three rats were needed to swim together in the cylinder to induce the stressful effects of the forced swim. Twelve male WT, 18 female WT, 11 male NOP KO and 10 female NOP KO rats underwent SPS for this study. Some male and female NOP KO rats included in forced swim threesomes were utilized for other experiments and were not part of the SPS tally for this paper. Experimenters were aware of the rats that underwent SPS and those that did not. The sample sizes and degrees of freedom reflect the number of animals in the study and treatment conditions. Outliers were defined using Grubbs’ analysis and excluded based on alpha = 0.05. Baseline CBF of Sham and SPS male and female rats was analyzed by two-way Analysis of Variance (2-way ANOVA) with Uncorrected Fisher’s LSD. Following TBI, CBF and AI_CBF_ in the 8 groups per genotype were analyzed using 2-way ANOVA with Tukey’s multiple comparison test where each *p* value is adjusted to account for multiple comparisons. Data will be provided upon request to the corresponding author.

## Acknowledgments

The authors would like to thank the animal facility and the Department of Comparative Medicine at the University of Oklahoma Harold Hamm Health Campus for taking care of the animals used in the study, and Dr. Anna Csiszar for her thoughtful discussions.

## Authors’ Contributions

S.M.: Data curation, formal analysis, investigation, methodology, validation, visualization, writing – original draft, writing – reviewing and editing. P.S.P.: Methodology, visualization, investigation, reviewing. K.M.S.: Conceptualization, data curation, formal analysis, funding acquisition, investigation, methodology, project administration, resources, software, supervision, validation, visualization, writing – reviewing and editing

## Statements and Declarations

### Ethical Considerations

All animal procedures were approved by the Institutional Animal Care and Utilization Committee of the University of Oklahoma Harold Hamm Health Campus in accordance with the National Institutes of Health Guide for the Care and Use of Laboratory Animals, and the Animal Care and Use Review Office of the Department of Defense.

### Consent to Participate

Not applicable.

### Consent for Publication

Not applicable.

### Declaration of Generative AI Use

The publicly available basic version of OpenAI was used to complement preliminary PubMed literature search only. It was not used for summarizing literature results, drafting, data analysis or interpretation. The authors are fully responsible for all materials contained in the paper.

### Data Availability

The data supporting the findings presented in this study are available from the corresponding author upon request.

### Authorship confirmation statement

Parts of the work have been presented earlier at the annual meetings of the National Neurotrauma Society (NNS) and the American Society for Pharmacology and Experimental Therapeutics (ASPET) where abstracts were published as part of their proceedings.

